# Interplay of yeast HMGB protein Hmo1 with the N-terminal tail of histone H3 in DNA damage tolerance and chromatin structure

**DOI:** 10.64898/2026.12.27.777014

**Authors:** Jinlong Huo, Jiarui Zhang, Xin Bi

## Abstract

HMGB proteins are evolutionally conserved non-histone chromosomal architectural proteins that modulate chromatin structure and dynamics. A canonical HMGB protein consists of one or more DNA-binding HMGB motifs and an acidic carboxy-terminal domain (CTD). *Saccharomyces cerevisiae* Hmo1 is a unique HMGB homolog that has a basic CTD instead of a canonical acidic one. Hmo1 plays diverse roles in genome maintenance and function such as the regulation of DNA damage tolerance (DDT) that allows DNA replication to bypass damage on the template. We recently found that Hmo1 is required for genotoxin-induced S phase checkpoint activation and the maintenance of negative DNA supercoiling as an indicator of chromatin. The molecular mechanism underlying Hmo1’s function in DDT has not been resolved. As a chromosomal architectural protein, Hmo1 may contribute to DDT by modulating chromatin structure. To test this notion, we examined the interplay of Hmo1 with core histones H3 and H4 in DDT by exploring genetic interactions of *HMO1* deletion (*hmo1Δ*) and a group of H3 and H4 mutations known to compromise nucleosome/chromatin stability and render yeast sensitive to genotoxins. We found that *hmo1Δ* suppresses genotoxin sensitivity caused by the H3-ΔNtT mutation (deletion of N-terminal tail, or NtT, of histone H3), but not the other histone mutations. This suggests that Hmo1 negatively regulates DDT when nucleosome conformation is altered in a certain way(s) such as that induced by H3-ΔNtT mutation. We also found that Hmo1 is no longer required for negative DNA supercoiling in H3-ΔNtT mutant. These findings are consistent with the notion that Hmo1 and H3-NtT counteract each other in regulating DNA damage tolerance and chromatin structure. Moreover, we found evidence that negative regulation of DTT by Hmo1 in H3-ΔNtT mutant does not depend on its CTD and is not driven by its activity in promoting checkpoint signaling.

## 1. Introduction

Eukaryotic DNA is packaged into chromatin that is critical for the maintenance and function of the genome. The basic unit of chromatin is the nucleosome composed of ~147 base pairs of DNA wrapping around a protein octamer made of two copies each of core histones H2A, H2B, H3, and H4 [1]. Each histone protein consists of a globular histone fold domain and an N-terminal tail (NtT) (and also a C-terminal tail for H2A) (e.g., H3-NtT shown in Fig. 1A). The highly basic and relatively unstructured/flexible NtTs protrude from the nucleosome core particle. Although NtTs are not required for the formation of the nucleosome core particle, they can interact with DNA and proteins in chromatin and affect the structure and stability of nucleosome/chromatin [2–4]. Nucleosomes are linked by linker DNA sequences to form the primary chromatin structure that can be folded into higher order structures with the help of linker histone H1 that binds linker DNA [5]. Chromatin compaction serves to protect the genome and regulate DNA accessibility. Cells employ chromatin modifying/remodeling mechanisms to fine-tune global or local chromatin structure to allow genome functions to take place. The high mobility group (HMG) proteins are evolutionally conserved non-histone chromosomal architectural proteins known to modulate chromatin structure and dynamics [6]. Of all the HMG proteins, HMGB proteins are the largest family. An HMGB protein consists of one or more characteristic HMG-boxes (or HMGB motifs) and an acidic carboxy-terminal domain (CTD). HMGB motifs can bind DNA in a sequence nonspecific fashion with a preference for altered DNA structures [6]. The CTD of an HMGB protein regulates its DNA binding activity [6]. Upon binding to DNA, HMGB proteins can distort DNA via bending and unwinding [6]. In mammals, HMGB proteins are known to interact with nucleosomes to evict the linker histone H1, rendering chromatin more accessible to other factors [7].

**Figure 1.**
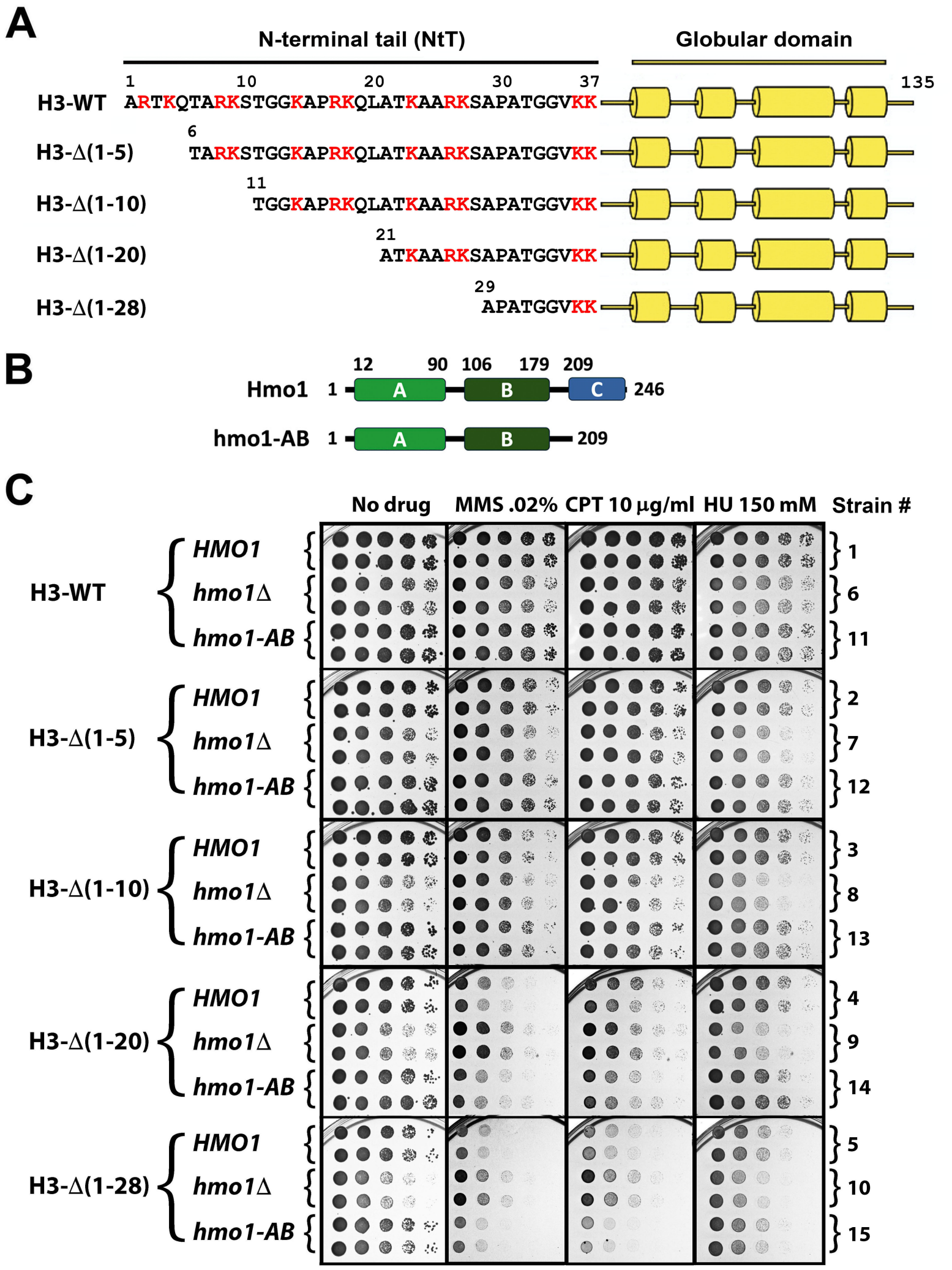
Interplay between Hmo1 and histone H3-N-terminal tail in cellular tolerance to genotoxins. (**A)** Domain structure of histone H3. The N-terminal tail (NtT) sequence and globular domain consisting of histone folds (yellow cylinders) of wild type histone H3 (H3-WT) and NtT truncation alleles are shown. The lysine (K) and arginine (R) residues in NtT are marked in red. (**B**) Domain structure of Hmo1. Top, intact Hmo1 bearing domains A and B (both HMGB motifs), and domain C (the C-terminal tail domain or CTD). Bottom, the hmo1-AB allele (Hmo1 deleted for the CTD). (**C**) The growth phenotypes of the indicated strains (#1–15 in Table 2) in the presence or absence of CPT, MMS, or HU are shown. Cells of two independent clones of each strain were grown to saturation and 10-fold serial dilutions of the culture were spotted on SC (synthetic complete) plate with or without (“No drug”) an indicated genotoxin. The plates were incubated for 3 days at 30 °C before their images were taken.

The abundant Hmo1 protein in *Saccharomyces cerevisiae* contains two HMGB motifs and is therefore categorized as an HMGB homolog [8–10] (Fig. 1B). However, interestingly, the C-terminal domain (CTD) of Hmo1 is lysine-rich and basic, which is opposite to the acidic CTD of a canonical HMGB protein but similar to the basic CTD of linker histone H1 [9,10]. In accordance with its unique domain structure, Hmo1 has been shown to possess functions of both HMGB and linker histone proteins [9,10]. For example, Hmo1 destabilizes nucleosomes/chromatin and aids in the recruitment of gene regulators, similarly as mammalian HMGB proteins [11–14] while also making chromatin more compact and refractory to nuclease digestion, similarly as linker histones [8,15]. Notably, the CTD of Hmo1 is required for its linker histone-like function [15]. What determines whether Hmo1 performs HMGB-like or linker histone-like functions in the cell has not been resolved. We recently showed that Hmo1 is required for maintaining the negative supercoiling of DNA *in vivo* [16]. This is consistent with the notion that Hmo1 modulate the formation or stability of nucleosome/chromatin since negative supercoiling of eukaryotic DNA reflects mainly the wrapping/coiling of nucleosomal DNA around the histone core that generates about 1 negative supercoil [17,18].

Hmo1 is associated with chromatin throughout the cell cycle and serves as a versatile regulator of many cellular activities including cell proliferation gene transcription, DNA damage repair, and DNA damage tolerance (DTT) [8,19–23]. DTT, also known as post-replication repair or DNA damage bypass, helps DNA replication to pass through unrepaired lesions in the template that would otherwise stall the progression of replication fork [24,25]. In a recent effort to gain insights into the role of Hmo1 in DDT, have found Hmo1 to functionally interact with multiple components of the genome integrity network, implicating Hmo1 in homology-directed DNA repair, replication-coupled chromatin assembly, and DNA damage checkpoint that participate in or impact DDT [16]. These results indicate that Hmo1 can contribute to, or regulate, DDT via multiple mechanisms. We also found evidence that whether CTD of Hmo1 contributes to DDT depends on the genetic background of the host [16].

The molecular mechanism underlying Hmo1’s function in DDT has yet to be elucidated. As a chromosomal architectural protein, Hmo1 may contribute to DDT by modulating chromatin structure. We tested this notion by examining the interplay of Hmo1 with core histones H3 and H4 in DDT. Certain mutations in histone H3 or H4 destabilize nucleosomes by weakening histone-DNA or histone-histone interactions. These mutations include H3-ΔNtT (histone H3 with its NtT deleted), H3-K56A (histone H3 with its lysine 56 changed to alanine), H3-K122A, and H4-Y88G that are known to sensitize cells to genotoxins [26–31]. We explored genetic interactions of these histone mutations with *hmo1Δ* in cellular tolerance to genotoxins. We found that *hmo1Δ* suppresses genotoxin sensitivity of H3-ΔNtT mutant but not the H3-K56A, H3-K122A, or H4-Y88G mutant. This result suggests that Hmo1 negatively impacts DDT when nucleosome conformation is altered in a certain way(s) such as that induced by H3-ΔNtT. We also found that Hmo1 is no longer required for negative DNA supercoiling in H3-ΔNtT mutant. These findings can be explained by assuming that Hmo1 and H3-NtT have antagonistic functions in regulating DDT and chromatin structure. We also showed that the CTD of Hmo1 is not required for its role in DDT in H3-ΔNtT mutant, arguing against an involvement of the linker histone-like activity of Hmo1. Moreover, we found evidence that negative regulation of DTT by Hmo1 in H3-ΔNtT mutant is not driven by its function in promoting checkpoint signaling.

## 2. Materials and Methods

### 2.1. Plasmids and Strains

Plasmids used in this work are listed in Table 1. They are yeast centromere plasmids bearing the wild type or mutated gene cassette *HHT1-HHF1* encoding histones H3 and H4. Plasmids pLO211 and pLO212 were made by inserting the EcoRI-*HHT1-HHF1*-EcoRI and EcoR-*HHT1-hhf1-Y88G*-EcoRI fragments from pMS337 and pMS364, respectively, at EcoRI site of pRS414 vector.

**Table 1.** Plasmids.

| **Number** | **Description** | **Source** |
|---|---|---|
| pMS337 | *CEN6-LEU2-HHT1-HHF1* | Ref. 32 |
| pCY348 | *CEN6-LEU2-hht1(Δ1-5)-HHF1* | Ref. 33 |
| pCY338 | *CEN6-LEU2-hht1(Δ1-10)-HHF1* | Ref. 33 |
| pCY318 | *CEN6-LEU2-hht1(Δ1-20)-HHF1* | Ref. 33 |
| pMS358 | *CEN6-LEU2-hht1(Δ1-28)-HHF1* | Ref. 32 |
| pMS364 | *CEN6-LEU2-HHT1-hht1-Y88G* | Ref. 26 |
| pEMH7 | *CEN6-TRP1-HHT1-HHF1* (a) | Ref. 27 |
| pJB-D9 | *CEN6-TRP1-hht1-K56A-HHF1* | Ref. 27 |
| pJB-E8 | *CEN6-TRP1-hht1-K122A-HHF1* | Ref. 27 |
| pLO211 | *CEN6-TRP1-HHT1-HHF1* (b) | This work |
| pLO212 | *CEN6-TRP1-HHT1-hht1-Y88G* | This work |

Yeast strains used are listed in Table 2. Strains YJZ1 through YJZ5 were made by replacing pMS329 plasmid in strain Y1838 with pMS337, pCY348, pCY338, pCY318, and pCY358, respectively. YJZ6 through YJZ10 were made by replacing *HMO1* open reading frame in YJZ1 through YJZ5, respectively, with *NatMX* cassette. YJZ11 through YJZ15 were derived from YJZ1 through YJZ5, respectively, by replacing wild type *HMO1* gene with a C-terminally truncated allele of ***HMO1*** tagged with *URA3* gene as previously described [15]. Strains YXB1543-3 through YXB1543-6 were made by replacing pRS412-*HHT2-HHF2* plasmid in strain YXB0916-1 with plasmids pJD-D9, pJD-E8, pLO211, and pLO212, respectively. Strains YXB1543-3h through YXB1543-6h were made by replacing *HMO1* open reading frame in YXB1543-3 through YXB1543-6, respectively, with *NatMX* cassette. Gene replacement was verified by PCR.

**Table 2.**
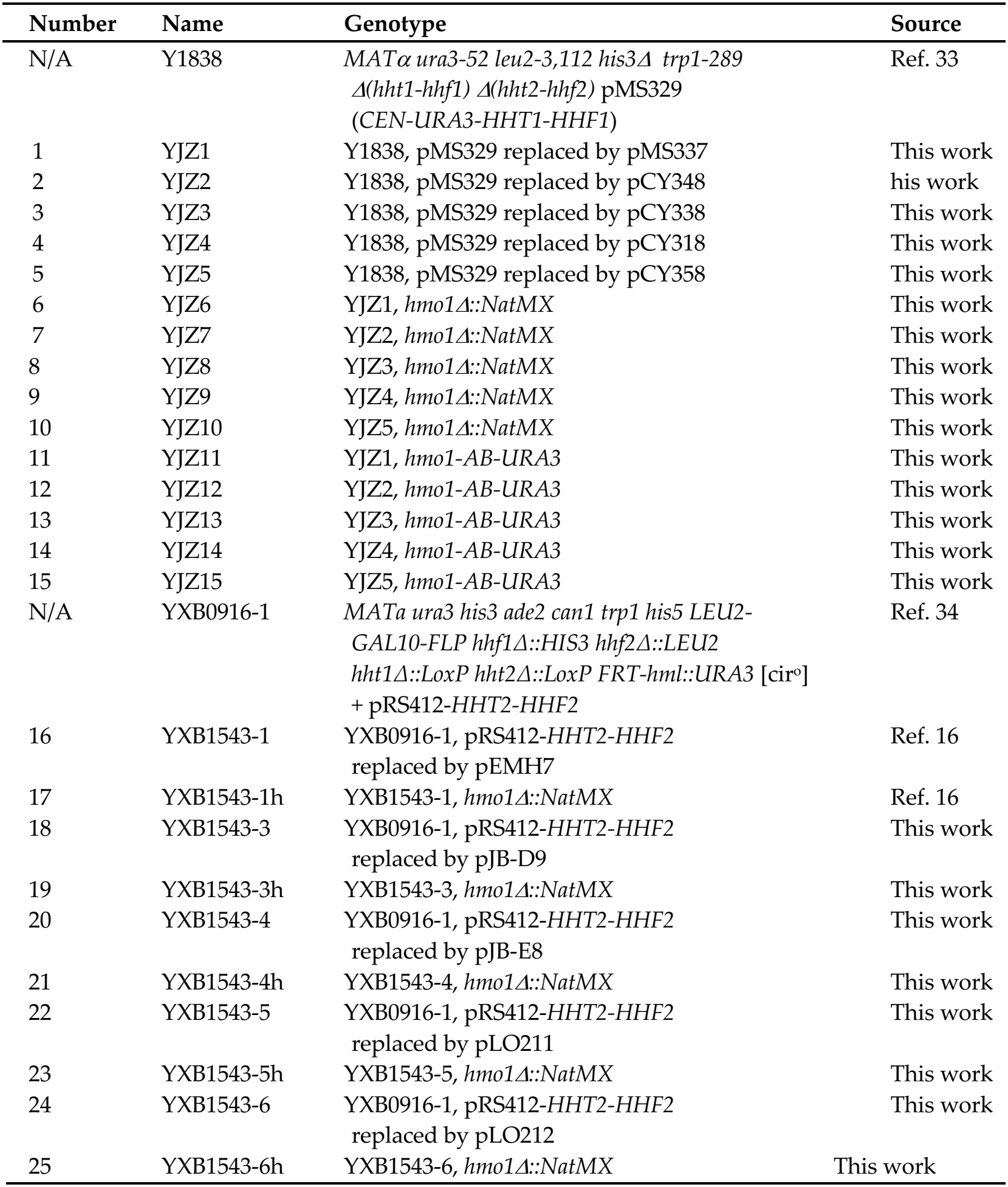
Yeast strains.

| **Number** | **Name** | **Genotype** | **Source** |
|---|---|---|---|
| N/A | Y1838 | *MATα ura3-52 leu2-3,112 his3Δ trp1-289 Δ(hht1-hhf1) Δ(hht2-hhf2)* pMS329 (*CEN-URA3-HHT1-HHF1*) | Ref. 33 |
| 1 | YJZ1 | Y1838, pMS329 replaced by pMS337 | This work |
| 2 | YJZ2 | Y1838, pMS329 replaced by pCY348 | his work |
| 3 | YJZ3 | Y1838, pMS329 replaced by pCY338 | This work |
| 4 | YJZ4 | Y1838, pMS329 replaced by pCY318 | This work |
| 5 | YJZ5 | Y1838, pMS329 replaced by pCY358 | This work |
| 6 | YJZ6 | YJZ1, *hmo1Δ::NatMX* | This work |
| 7 | YJZ7 | YJZ2, *hmo1Δ::NatMX* | This work |
| 8 | YJZ8 | YJZ3, *hmo1Δ::NatMX* | This work |
| 9 | YJZ9 | YJZ4, *hmo1Δ::NatMX* | This work |
| 10 | YJZ10 | YJZ5, *hmo1Δ::NatMX* | This work |
| 11 | YJZ11 | YJZ1, *hmo1-AB-URA3* | This work |
| 12 | YJZ12 | YJZ2, *hmo1-AB-URA3* | This work |
| 13 | YJZ13 | YJZ3, *hmo1-AB-URA3* | This work |
| 14 | YJZ14 | YJZ4, *hmo1-AB-URA3* | This work |
| 15 | YJZ15 | YJZ5, *hmo1-AB-URA3* | This work |
| N/A | YXB0916-1 | *MATa ura3 his3 ade2 can1 trp1 his5 LEU2-GAL10-FLP hhf1Δ::HIS3 hhf2Δ::LEU2 hht1Δ::LoxP hht2Δ::LoxP FRT-hml::URA3* [cir<sup>o</sup>] + pRS412-*HHT2-HHF2* | Ref. 34 |
| 16 | YXB1543-1 | YXB0916-1, pRS412-*HHT2-HHF2* replaced by pEMH7 | Ref. 16 |
| 17 | YXB1543-1h | YXB1543-1, *hmo1Δ::NatMX* | Ref. 16 |
| 18 | YXB1543-3 | YXB0916-1, pRS412-*HHT2-HHF2* replaced by pJB-D9 | This work |
| 19 | YXB1543-3h | YXB1543-3, *hmo1Δ::NatMX* | This work |
| 20 | YXB1543-4 | YXB0916-1, pRS412-*HHT2-HHF2* replaced by pJB-E8 | This work |
| 21 | YXB1543-4h | YXB1543-4, *hmo1Δ::NatMX* | This work |
| 22 | YXB1543-5 | YXB0916-1, pRS412-*HHT2-HHF2* replaced by pLO211 | This work |
| 23 | YXB1543-5h | YXB1543-5, *hmo1Δ::NatMX* | This work |
| 24 | YXB1543-6 | YXB0916-1, pRS412-*HHT2-HHF2* replaced by pLO212 | This work |
| 25 | YXB1543-6h | YXB1543-6, *hmo1Δ::NatMX* | This work |

### 2.2. Testing Yeast Growth Phenotype

Yeast cells of each strain were grown in synthetic complete (SC) liquid medium overnight to saturation. The culture was then subjected to ten-fold serial dilutions and spotted on SC plates with or without a genotoxin. The plates were scanned after being incubated at 30°C for 3 days.

### 2.3. SDS-PAGE and Western Blotting

Yeast cells of each strain were grown to log phase at 30°C followed by incubation with or without 0.02% MMS, 5 μg/mL CPT, or 0.2 M HU at 30 °C for 90 min. Protein extract from each sample of culture was then obtained by TCA extraction [35]. Ten micrograms of total proteins were subjected to SDS-PAGE on a 4–12% gradient gel. Western blotting was done using a LI-COR Odyssey CLx Infrared Imaging System (LI-COR Biosciences, Lincoln, NE, USA). The antibody used was goat polyclonal anti-Rad53 (yC-19: sc6749, Santa Cruz Biotechnology, Santa Cruz, CA, USA) and secondary antibody was LI-COR IRDye 800CW donkey anti-goat IgG (H+L) 926-32214.

### 2.4. Examination of plasmid DNA supercoiling

Cells were grown at 30°C to late log phase in liquid SC. Nucleic acids were isolated from the cells by glass bead method followed by 0.8% agarose gel electrophoresis in 0.5 × TPE (45 mM Tris, 45 mM phosphate, 1 mM EDTA, pH 8.0) buffer containing 12 μg/mL chloroquine. After Southern blotting, the membrane was hybridized with a radioactively labeled 2μ plasmid fragment and exposed to a phosphor screen. The screen was scanned on a phosphorimager to detect the topoisomers of 2μ plasmid.

## 3. Results

### 3.1. Hmo1 negatively regulates DDT in cells expressing histone H3 lacking its NtT

Histone tails play a critical role in regulating nucleosome/chromatin stability and dynamics [2–4]. Among all histone tails, the N-terminal tail of histone H3 (H3-NtT) consisting of residues 1-37 is the longest (Fig. 1A). It interacts with linker DNA at the entry/exit region of the nucleosome and acts as an electrostatic clamp to mechanically stabilize nucleosomes [36]. Removing or mutating the H3-NtT increases DNA unwrapping/breathing, promotes nucleosome sliding, and alters how chromatin-binding factors such as chromatin remodelers and transcription factors access DNA [3,37–40].

The NtTs of histones also play a role in cellular tolerance to genotoxins [41]. Deletion of aminos acids 1-30 of histone H3 has been shown to sensitize yeast to the genotoxin methyl methanesulfonate (MMS) that methylates DNA and stalls DNA replication [42] if the methylated base is not removed by base excision repair before DNA replication [41]. Here we showed that increasingly larger deletions from the N-terminus (from 5 to 28 residues) of histone H3 make cells progressively more sensitive to MMS (Fig. 1C, compare growth phenotypes of strains 1-5 on MMS-containing medium). Notably, H3-Δ(1-20) and H3-Δ(1-28) mutants were hypersensitive to MMS (Fig. 1C, MMS panel, compare strains 4 and 5 to 1). Similar results were obtained regarding yeast sensitivity to the genotoxin camptothecin (CPT) or, to a lesser extent, hydroxyurea (HU) (Fig. 1C, growth phenotypes of strains 1-5 on CPT or HU-containing medium). CPT is a DNA topoisomerase I (Topo I) inhibitor/poison that traps Topo I in the cleavable complex that can block DNA replication and cause strand breaks [43,44], whereas HU induces replicative stress by inhibiting ribonucleotide reductase and compromising dNTP production [45,56]. As cells employ DDT mechanism to counter replicative stress caused by MMS, CPT, or HU, the above results demonstrated a general role of H3-NtT in DDT. The correlation between the length of H3-NtT truncation and the severity of genotoxin sensitivity (Fig. 1C) may reflect a need for enough positively charged residues in H3-NtT for efficient DDT.

To explore the interplay between Hmo1 and histone H3-NtT in DDT, we examined the effect of *hmo1Δ* on yeast tolerance to genotoxins in mutants expressing histone H3 with truncated NtT. We noticed that *hmo1Δ* reduced uninterrupted growth of these mutants especially H3-Δ(1-28) mutant (Fig. 1C, “No drug” panel, compare growth of 5 and 10), revealing a synthetic effect of *hmo1D* and H3-DNtT (deletion of NtT of H3) on cell growth. This indicates that Hmo1 and H3-NtT play redundant functions in cell proliferation. We found that hmo1Δ suppressed MMS-sensitivity of H3-Δ(1-20) and H3-Δ(1-28) mutants (Fig. 1C, MMS panel, compare 9 to 4 and 10 to 5). It also suppressed CPT-sensitivity of H3-Δ(1-28) mutant (Fig. 1C, CPT panel, compare10 to 5). These results reveal a negative impact of Hmo1 on cellular tolerance to MMS and CPT in H3-ΔNtT mutant. On the other hand, hmo1D didn’t suppress HU-sensitivity of H3-Δ(1-20) or H3-Δ(1-28) mutant (Fig. 1C, HU panel, compare 9 to 4 and 10 to 5). These results indicate that Hmo1 modulates DDT in H3-ΔNtT mutant in a genotoxin-specific fashion, which may reflect the fact that HU acts mechanistically differently from MMS and CPT to cause genotoxicity.

We recently found evidence indicating that whether the CTD of Hmo1 is required for its function in DDT depends on the genetic background of the host [16]. Here we examined whether CTD participates in the function of Hmo1 in DDT in histone H3-NtT truncation mutants. We found that deletion of CTD of Hmo1 (*hmo1-AB*) generally had little or no effect on the growth of any mutant in the absence or presence of MMS, CPT, or HU (Fig. 1C, compare 6-10 to 11-15, respectively). Therefore, unlike *hmo1D*, the *hmo1-AB* mutation did not have any impact on cell proliferation or cellular tolerance of nay of H3-NtT truncation mutant to MMS, CPT or HU. As such, the CTD of Hmo1 is not required for its function in cell proliferation and DDT in histone H3-NtT truncation mutants.

### 3.2. Functional interactions of Hmo1 with histone H3 and H4 residues important for nucleosome stability in DDT

Given that H3-ΔNtT affects the structure and stability of nucleosome core particle, suppression of MMS- and CPT-sensitivity of H3-ΔNtT mutant by *hmo1Δ* (Fig. 1C) may reflect a general, Hmo1-mediated, negative regulation of DDT when nucleosome structure/stability is compromised. To test this notion, we examined whether *hmo1Δ* also suppresses MMS- and CPT-sensitivity of cells bearing other histone mutations that affect nucleosome structure/stability including H3-K56A, H3-K122A, and H4-Y88G.

Lysine 56 of histone H3 (H3-K56) resides on the nucleosome lateral surface near the DNA entry-exit point and contacts DNA phosphodiester backbone *via* a H_2_O-bridged hydrogen bond [1,47]. Removal of the positive charge of H3-K56 *via* acetylation or mutation such as H3-K56A weakens histone-DNA interaction at the entry-exit point and reduces nucleosome stability [28,48]. The H3-K56A mutation has been shown to sensitize yeast to MMS, CPT, and HU [27,28,49] (Fig. 2A, compare 18 to 16). We found the H3-K56A *hmo1Δ* double mutant was similarly sensitive to MMS, CPT, and HU as H3-K56A single mutant (Fig. 2A, compare 18 and 19), demonstrating a dominance of H3-K56A to *hmo1Δ*.

**Figure 2.**
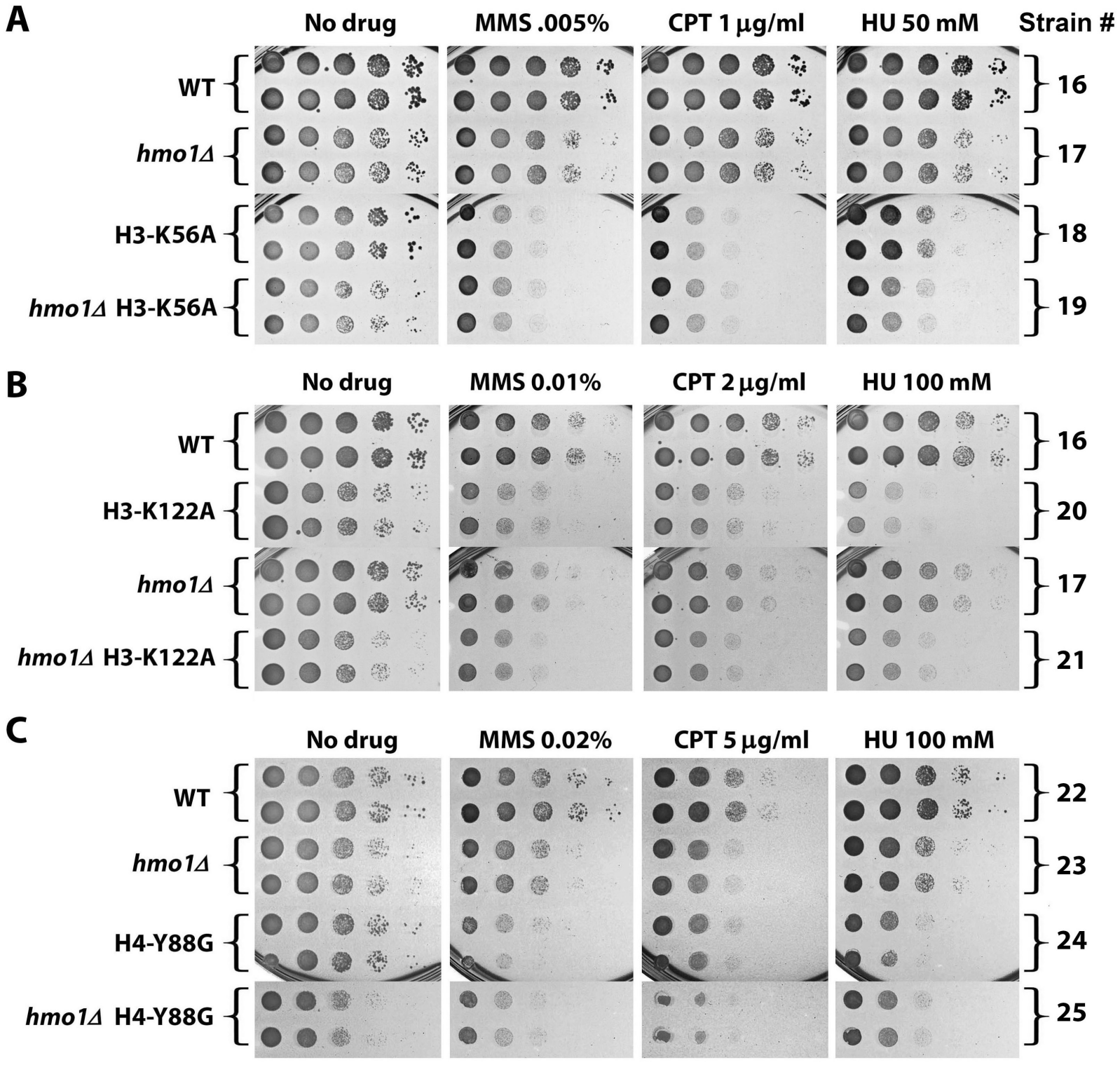
The histone H3-K56A, H3-K122A, and H4-Y88G mutations are dominant over *hmo1Δ* in affecting cellular tolerance to genotoxins. Growth phenotypes of two independent clones of each of the indicated strains (#16-25 in Table 2) in the presence or absence of CPT, MMS, or HU are shown.

Lysine 122 of histone H3 (H3-K122) is located at the dyad axis on the nucleosome lateral surface and directly interacts with DNA backbone electrostatically [1]. Removing the positive charge of H3-K122 by acetylation decreases histone-DNA interaction and increases nucleosome mobility *in vitro* [50–52]. We showed that the H3-K122A mutation predicted to also reduce histone-DNA interaction at the dyad axis renders yeast sensitive to MMS, CPT, and HU (Fig. 2B, compare 16 and 20). The H3-K122A mutation reduced the unperturbed growth rate of the host, which was exacerbated by *hmo1Δ* (Fig. 2B, “No drug” panel, compare 20 and 21 to 16), indicating that H3-K122 and Hmo1 have overlapping functions in cell proliferation. The sensitivity of H3-K122A mutant to MMS, CPT, or HU was not affected by *hmo1Δ* (Fig. 2B, compare 20 and 21). Therefore, H3-K122A is dominant to *hmo1Δ* in DDT.

The above results indicates that Hmo1 does not negatively regulate DDT in cells bearing unstable nucleosomes due to disruption of *histone-DNA* interactions at the entry-exit point or dyad axis (by the H3-K56A or H3-K122A mutation). We next asked whether Hmo1 negatively impacts DDT in cells bearing unstable nucleosomes due to disruption of *histone-histone* interactions. The aromatic benzene ring of the side chain of tyrosine 88 in the globular domain of histone H4 (H4-Y88) is involved in hydrophobic interactions between the H3/H4 tetramer and H2A/H2B dimer [1,26]. The H4-Y88G mutation removes the aromatic ring at residue 88 and is believed to compromise H3/H4-H2A/H2B interaction. This mutation has been shown to render cells sensitive to MMS [26,31] (Fig. 2C, MMS panels, compare 22 and 24). We showed here that H4-Y88G also sensitizes cells to CPT and HU (Fig. 2C, CPT and HU panels, compare 22 and 24). This result suggests that hydrophobic interactions between H3/H4 and H2A/H2B mediated by H4-Y88 is important for DDT. Deletion of *HMO1* from H4-Y88G mutant had little or no effect on MMS-, CPT- or HU-sensitivity (Fig. 2C, compare 24 and 25). Therefore, like H3-K56A and H3-K122A, H4-Y88G is also dominant over *hmo1Δ* in affecting DDT. In summary, Hmo1 does not negatively impact DDT in H3-K56A, H3-K122A, or H4-Y88G mutant as it does in H3-ΔNtT mutant.

### 3.3. Interplay of Hmo1 and H3-NtT in DDT is not linked to the function of Hmo1 in promoting S-phase checkpoint signaling

MMS, CPT, and HU all induce the activation of S-phase checkpoint leading to the phosphorylation of the central effector kinase Rad53 [53]. We recently showed that *hmo1Δ* reduces MMS-induced Rad53 phosphorylation (Rad53-P), demonstrating a role of Hmo1 in promoting MMS-induced S-phase checkpoint signaling [16] (Fig. 3, MMS panel, compare 1 and 6). Here we showed that *hmo1Δ* also reduces CPT- or HU-induced Rad53-P (Fig. 3, CPT and HU panels, compare 1 and 6). We found that truncation of NtT of histone H3 had little or no effect on the level of Rad53-P induced by MMS, CPT, or HU (e.g., Fig. 3, compare 5 and 1), indicating that H3-NtT is not required for checkpoint activation induced by genotoxins. This result implies that the MMS-, CPT-, or HU-sensitivity caused by H3-ΔNtT (Fig. 1C) is not due to a change in checkpoint signaling. *HMO1* deletion reduced Rad53-P induced by MMS, CPT, or HU in H3-NtT truncation mutants similarly as in H3-WT strain (e.g., Fig. 3, compare 6 and 10). Therefore, H3-ΔNtT mutation did not affect the ability of Hmo1 to promote checkpoint signaling. As such, the negative impact of Hmo1 on MMS- or CPT-tolerance in H3-ΔNtT mutant (Fig. 1C) is not caused by a change in the function of Hmo1 in checkpoint signaling.

**Figure 3.**
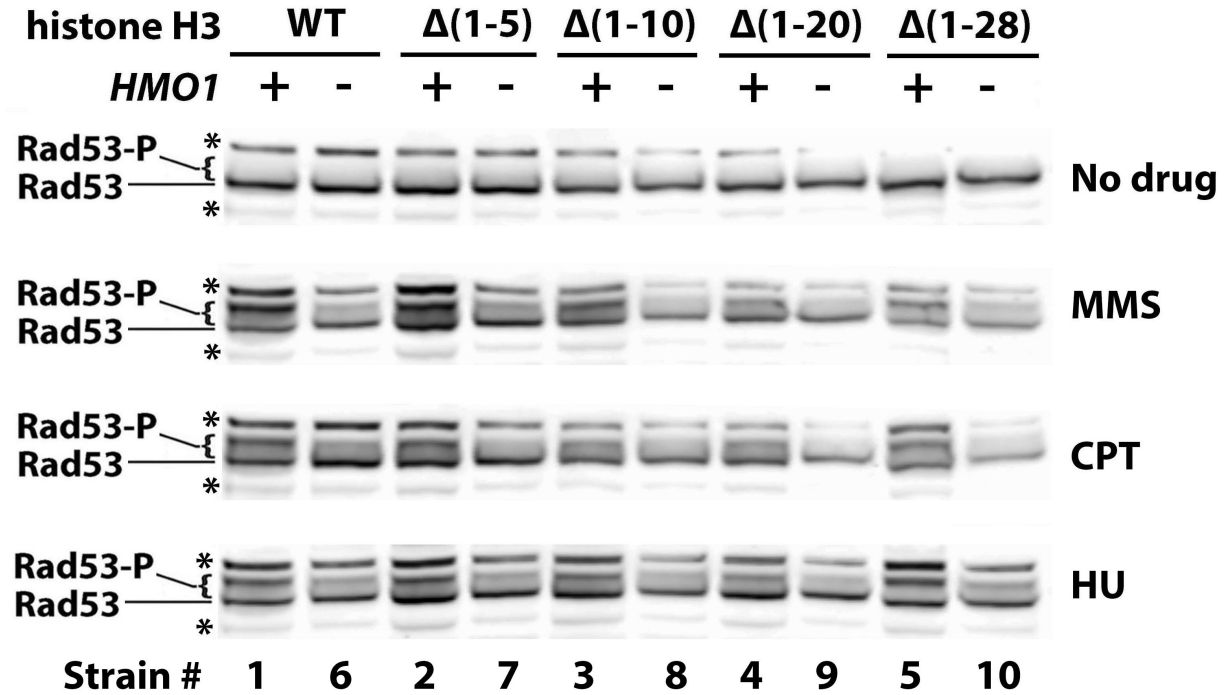
N-terminal deletion of histone H3 does not affect S-phase checkpoint signaling promoted by Hmo1. Log-phase cells of each indicated strain were treated without (“No drug”) or with MMS, CPT, or HU for 90 min. Protein extract from each culture was subjected to SDS-PAGE and Western blotting. Rad53 was detected with a Rad53 antibody. Rad53-P, phosphorylated Rad53 protein. The asterisk denotes a protein/band in the protein extract that cross-reacted with the Rad53 antibody which can serve as an internal loading control.

### 3.4. Interplay of Hmo1 and H3-NtT in modulating DNA supercoiling as an indicator of chromatin structure

As Hmo1 is an abundant chromosomal architectural protein, its interplay with H3-NtT in regulating DDT (Fig. 1C) might stem from a functional interaction between Hmo1 and H3-NtT in modulating chromatin structure. We have recently found that Hmo1 promotes negative DNA supercoiling as a proxy of chromatin structure *in vivo* [16]. We examined whether this function of Hmo1was affected by H3-ΔNtT mutation by monitoring the supercoiling of the native 2-micron plasmid (2μ) in *hmo1Δ* and H3-ΔNtT single and double mutants as well as wild type cells. The topoisomers of 2μ plasmid isolated from yeast were resolved by gel electrophoresis in the presence of chloroquine. As expected, *hmo1Δ* reduced 2m negative supercoiling (as measured by the relative position of the center of distribution of topoisomers) by a linking number difference (ΔLk) of 1 (Fig. 4, compare lanes 1 and 6). We found that, unlike *hmo1Δ*, H3-ΔNtT *per se* had no effect on 2μ supercoiling of (Fig. 4, compare lanes 1 and 5), which is consistent with the fact that H3-NtT is not directly involved in the formation of the nucleosomal core particle that constrains the supercoiling of nucleosomal DNA [1,17].

**Figure 4.**
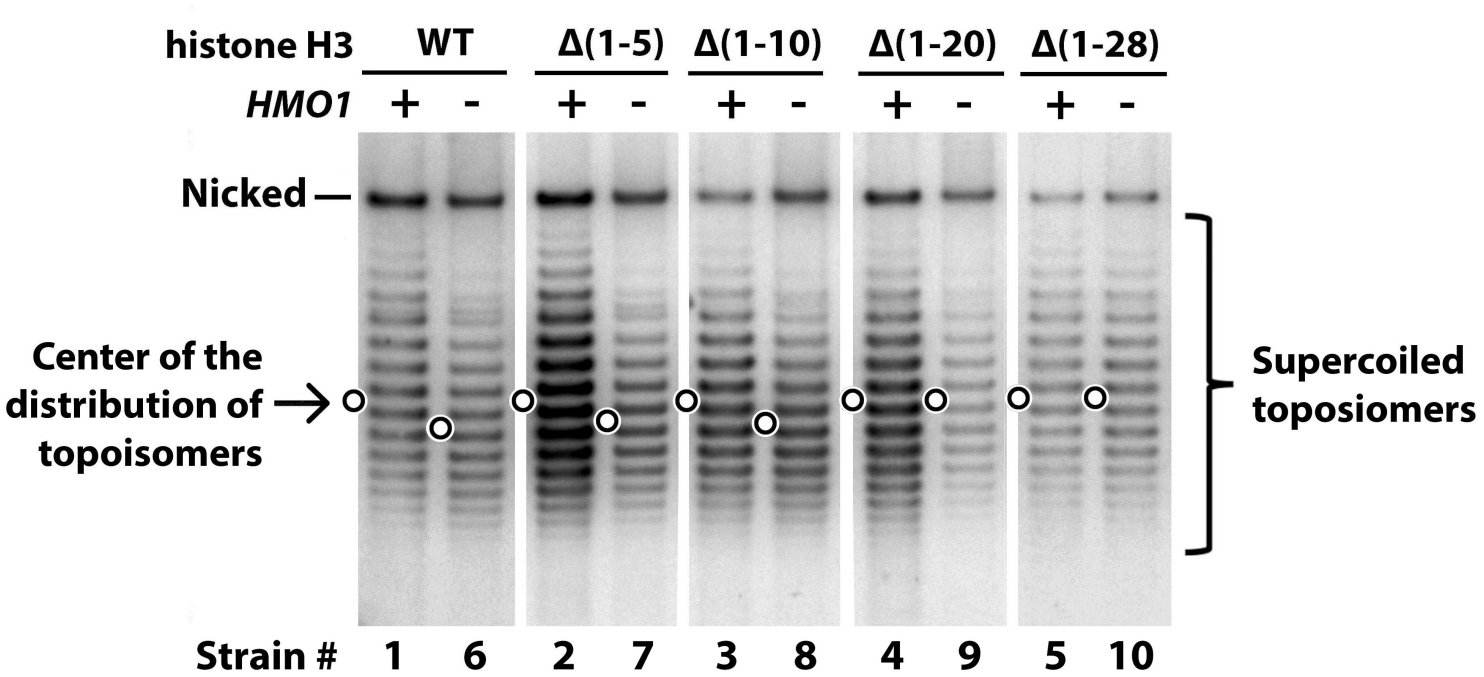
Interplay of Hmo1 and histone H3-N-terminal tail in maintaining negative DNA supercoiling. Nucleic acids isolated from each indicated strain were subjected to agarose gel electrophoresis in the presence of 12 μg/mL chloroquine. Southern hybridization was then used to detect the 2μ plasmid. More negatively supercoiled 2μ topoisomers migrate more slowly under the electrophoresis conditions used in this work. The position of nicked/relaxed 2μ plasmid is indicated. The center of distribution of topoisomers of 2μ plasmid from each strain is marked by a circle on the left of the lane.

We found that that *hmo1Δ* reduced 2μ supercoiling in H3-Δ(1-5) and H3-Δ(1-10) mutants, similarly as in H3-WT cells (Fig. 4, compare 2 to 7 and 3 to 8). On the other hand, *hmo1Δ* failed to decrease 2μ supercoiling in H3-Δ(1-20) and H3-Δ(1-28) mutants (Fig. 4, compare 4 to 9 and 5 to 10). These results revealed that in the absence of NtT of histone H3, Hmo1 is not required for maintaining negative DNA supercoiling in yeast, suggesting that the change in nucleosome structure/dynamics caused by H3-ΔNtT influences how Hmo1 modulates chromatin structure. Interestingly, this correlates with the negative impact of Hmo1 on cellular tolerance to MMS and CPT in H3-Δ(1-20) and H3-Δ(1-28) mutants (Fig. 1C). It is tempting to propose that the interplay between Hmo1 and H3-NtT in modulating chromatin underlies that in regulating DDT.

## 4. Discussion

In this work, we examined the interplay of Hmo1 with the NtT of histone H3 in DDT and chromatin structure. We found evidence indicating that Hmo1 negatively regulates yeast tolerance to genotoxins MMS and CPT in cells expressing histone H3 lacking its NtT (Fig. 1C). H3-NtT contributes to nucleosome stability and the H3-ΔNtT mutation renders nucleosomes less stable and more accessible to chromatin binding factors [2–4,36,38]. It is possible that Hmo1 would generally negatively impacts DDT when nucleosome/chromatin stability is compromised. However, despite that the H3-K56A, H3-K122A, and H4-Y88G mutations each also destabilize nucleosomes/chromatin like H3-ΔNtT [1,26,47,48,50–52], Hmo1 does not affect MMS- or CPT-tolerance of the H3-K56A, H3-K122A, and H4-Y88G mutants. As such, how Hmo1 functions in DDT in cells with unstable nucleosome/chromatin seems to depend on the distinct nature of change in nucleosome conformation that causes nucleosome instability. Consistent with this notion, the H3-ΔNtT, H3-K56A, H3-K122A, and H4-Y88G mutations destabilize nucleosome/chromatin *via* different mechanisms, which likely results in distinct conformations of the nucleosome. The highly positively charged H3-NtT is known to bind linker DNA to control DNA breathing, stabilizing nucleosome structure [54]. H3-K56 on the nucleosome lateral surface contributes to nucleosome stability by contacting DNA backbone *via* a hydrogen bond near the DNA entry-exit points of the nucleosome [1,47], whereas H3-K122 on the nucleosome lateral surface does so by directly interacting with DNA electrostatically at the dyad axis of the nucleosome [1]. H4-Y88 is involved in hydrophobic interactions between H3/H4 tetramer and H2A/H2B dimer [1,26]. We posit that it is the unique configuration of nucleosome/chromatin bearing histone H3 lacking NtT that allows Hmo1 to negatively impact DDT.

We found evidence that the negative regulation of DDT in H3-ΔNtT mutant by Hmo1 is not dependent on its CTD (Fig. 1C). The CTD of Hmo1 is required for its linker histone-like features including the abilities to bend DNA and to compact and protect the genome [15,21,55,56]. On the other hand, CTD is dispensable for Hmo1’s intrinsic ability to bind DNA mediated by its HMGB motifs in a sequence non-specific fashion [55–57]. Like canonical mammalian HMGB proteins, Hmo1 has been shown to disrupt nucleosomes [11,12]. It does so by preferentially binding to nucleosomal DNA over linker DNA [11,12]. The CTD-independent negative impact of Hmo1 on DDT in H3-ΔNtT mutant is likely mediated by Hmo1’s HMGB-like activity of nucleosome disruption instead of linker histone-like function of chromatin compaction. Along these lines, it is possible that Hmo1 and H3-NtT play antagonist roles in keeping the nucleosome/chromatin in a *balanced state* that is conducive to efficient DDT. In H3-ΔNtT mutant, nucleosome/chromatin assumes an *unstable state* not situatable for DDT, compromising cellular tolerance to genotoxins. In H3-ΔNtT *hmo1Δ* double mutant, nucleosome/chromatin is in an *intermediate state* that allows DDT to occur at a reduced level compared to that in wild type cells.

Hmo1 is required for S phase checkpoint signaling reflected by Rad53 phosphorylation induced by genotoxins MMS, CPT, or HU [16] (Fig. 3). We found while H3-ΔNtT mutation compromises cellular tolerance to genotoxins, it has no effect on checkpoint signaling or the ability of Hmo1 to promote checkpoint signaling (Fig. 3). Therefore, the negative regulation of DDT in H3-ΔNtT mutant by Hmo1 is not related to its function in checkpoint signaling.

We have shown that *hmo1Δ* reduces the supercoiling of 2m plasmid, demonstrating an ability of Hmo1 to promote DNA supercoiling as an indicator of chromatin formation/structure [16]. However, *hmo1Δ* failed to reduce 2μm supercoiling in H3-ΔNtT mutant (Fig. 4), indicating that Hmo1 is no longer needed for maintaining negative supercoiling of DNA in chromatin bearing histone H3 lacking its NtT. This finding demonstrates an interplay of Hmo1 and H3-NtT in DNA supercoiling. Although NtTs of histones H3 and H4 are not required for the formation of nucleosome core particle, they together contribute to the level of negative DNA supercoiling constrained in the nucleosome *in vitro* [58]. However, H3-ΔNtT mutation does not affect 2μ supercoiling (Fig. 4), indicating that removal of NtT from histone H3 alone does not impact DNA supercoiling *in vivo*.

The ability of Hmo1 to promote negative DNA supercoiling in yeast is not dependent on its CTD and by inference its linker histone-like functions such as chromatin compaction [16]. Hom1 was recently found to be enriched in the boundaries of genes transcribed by RNA polymerase II (RNAPII) and, together with topoisomerases I and II, serves to maintain a shared topological architecture of these genes [20]. Disruption of such architecture of a gene results in a reduction in histone/nucleosome abundance across the gene [20]. Given that the major source of negative DNA supercoiling in eukaryotes is DNA wrapping in nucleosomes, we propose that *hmo1Δ* reduces negative DNA supercoiling by decreasing nucleosome density within RNAPII genes as a result of disruption of gene architecture. Since reducing nucleosome density likely involves chromatin remodeling and histone NtTs are important for recruitment of chromatin remodelers [39,40], it is possible that H3-ΔNtT suppress the effect of *hmo1Δ* on DNA supercoiling (Fig. 4) by compromising chromatin remodeling and countering the decline of nucleosome density within RNAPII genes. Whether the functional interaction of Hmo1 and H3-NtT in modulating DNA supercoiling is mechanistically related to their interplay in regulating DDT awaits further investigation.

## Acknowledgments

We thank the Department of Biology at University of Rochester for support. We thank Lars Oslen for making plasmids pLO211 and pLO212 and Drs Anne Grove (Louisiana State University), Randall Morse (University at Albany), Mitchell Smith (University of Virginia), Maria Santisteban (University of Virginia), Jef Boeke (University of New York) for their gifts of plasmids and yeast strains.

## Abbreviations

CTD: carboxy-terminal domain
CPT: camptothecin
DDT: DNA damage tolerance
HMG: high mobility group
HU: hydroxyurea (HU)
MMS: methyl methanesulfonate
NtT: N-terminal tail
RNAPII: RNA polymerase II
SC: synthetic complete
Topo I: topoisomerase I
2μ: 2-micron plasmid

## Notes

### Competing Interest Statement

The authors have declared no competing interest.

## References

1. Luger, K.; Mäder, A.W.; Richmond, R.K.; Sargent, D.F.; Richmond, T.J. Crystal structure of the nucleosom core particle at 2.8 A resolution. Nature 1997, 389, 251–260. 10.1038/38444. PMID: 9305837.

2. Zheng C, Hayes JJ. Structures and interactions of the core histone tail domains Biopolymers. 2003 Apr;68(4):539–46. doi: 10.1002/bip.10303.PMID: 12666178

3. Iwasaki, W., Miya, Y., Horikoshi, N., Osakabe, A., Taguchi, H., Tachiwana, H., Shibata, T., Kagawa, W., & Kurumizaka, H. Contribution of histone N-terminal tails to the structure and stability of nucleosomes. FEBS Open Bio, 2013, 3, 363–369.

4. Li Z, Kono H. Distinct Roles of Histone H3 and H2A Tails in Nucleosome Stability. Sci Rep. 2016 Aug 16;6:31437. doi: 10.1038/srep31437.PMID: 27527579

5. Hergeth, S.P.; Schneider, R. The H1 linker histones: Multifunctional proteins beyond the nucleosomal core particle. EMBO Rep. 2015, 16, 1439–1453. 10.15252/embr.201540749.

6. Stros, M. HMGB proteins: Interactions with DNA and chromatin. Biochim. Biophys. Acta (BBA) Gene Regul. Mech. 2010, 1799, 101–113. 10.1016/j.bbagrm.2009.09.008. PMID: 20123072.

7. Postnikov, Y.V.; Bustin, M. Functional interplay between histone H1 and HMG proteins in chromatin. Biochim. Biophys. Acta (BBA) Gene Regul. Mech. 2016, 1859, 462–467. 10.1016/j.bbagrm.2015.10.006.

8. Lu, J.; Kobayashi, R.; Brill, S.J. Characterization of a high mobility group 1/2 homolog in yeast. J. Biol. Chem. 1996, 271, 33678–33685. 10.1074/jbc.271.52.33678. PMID: 8969238.

9. Panday, A.; Grove, A. Yeast HMO1: Linker Histone Reinvented. Microbiol. Mol. Biol. Rev. 2017, 81, e00037–16. 10.1128/MMBR.00037-16. PMID: 27903656.

10. Bi, X. Hmo1: A versatile member of the high mobility group box family of chromosomal architecture proteins. World J. Biol. Chem. 2024, 15, 97938. 10.4331/wjbc.v15.i1.97938. PMID: 39156122.

11. McCauley, M.J.; Huo, R.; Becker, N.; Holte, M.N.; Muthurajan, U.M.; Rouzina, I.; Luger, K.; Maher, L.J., 3rd; Israeloff, N.E.; Williams, M.C. Single and double box HMGB proteins differentially destabilize nucleosomes. Nucleic Acids Res. 2019, 47, 666–678. 10.1093/nar/gky1119. PMID: 30445475.

12. Malinina, D.K.; Sivkina, A.L.; Korovina, A.N.; McCullough, L.L.; Formosa, T.; Kirpichnikov, M.P.; Studitsky, V.M.; Feofanov, A.V. Hmo1 Protein Affects the Nucleosome Structure and Supports the Nucleosome Reorganization Activity of Yeast FACT. Cells 2022, 11, 2931. 10.3390/cells11192931. PMID: 36230893.

13. Hepp, M.I.; Smolle, M.; Gidi, C.; Amigo, R.; Valenzuela, N.; Arriagada, A.; Maureira, A.; Gogol, M.M.; Torrejón, M.; Workman, J.L.; et al. Role of Nhp6 and Hmo1 in SWI/SNF occupancy and nucleosome landscape at gene regulatory regions. Biochim. Biophys. Acta Gene Regul. Mech. 2017, 1860, 316–326. 10.1016/j.bbagrm.2017.01.002. PMID: 28089519.

14. Amigo, R.; Farkas, C.; Gidi, C.; Hepp, M.I.; Cartes, N.; Tarifeño, E.; Workman, J.L.; Gutiérrez, J.L. The linker histone Hho1 modulates the activity of ATP-dependent chromatin remodeling complexes. Biochim. Biophys. Acta Gene Regul. Mech. 2022, 1865, 194781. 10.1016/j.bbagrm.2021.194781. PMID: 34963628.

15. Panday, A.; Grove, A. The high mobility group protein HMO1 functions as a linker histone in yeast. Epigenetics Chromatin 2016, 9, 13. 10.1186/s13072-016-0062-8. PMID: 27030801.

16. Huo J, Wei A, Guo N, Wang R, Bi X. The Yeast HMGB Protein Hmo1 Is a Multifaceted Regulator of DNA Damage Tolerance. Int J Mol Sci. 2025 Apr 1;26(7):3255. doi: 10.3390/ijms26073255.PMID: 40244093

17. Simpson, R.T.; Thoma, F.; Brubaker, J.M. Chromatin reconstituted from tandemly repeated cloned DNA fragments and core histones: A model system for study of higher order structure. Cell 1985, 42, 799–808. 10.1016/0092-8674(85)90276-4. PMID: 2996776.

18. Segura J, Joshi RS, Díaz-Ingelmo O, Valdés A, Dyson S, Martínez-García B, Roca J. Intracellular nucleosomes constrain a DNA linking number difference of −1.26 that reconciles the Lk paradox Nat Commun. 2018 Sep 28;9(1):3989. doi: 10.1038/s41467-018-06547-w.PMID: 30266901

19. Bermejo, R.; Capra, T.; Gonzalez-Huici, V.; Fachinetti, D.; Cocito, A.; Natoli, G.; Katou, Y.; Mori, H.; Kurokawa, K.; Shirahige, K.; et al. Genome-organizing factors Top2 and Hmo1 prevent chromosome fragility at sites of S phase transcription. Cell 2009, 138, 870–884. 10.1016/j.cell.2009.06.022. PMID: 19737516.

20. Achar, Y.J.; Adhil, M.; Choudhary, R.; Gilbert, N.; Foiani, M. Negative supercoil at gene boundaries modulates gene topology. Nature 2020, 577, 701–705. 10.1038/s41586-020-1934-4. PMID: 31969709.

21. Panday, A.; Xiao, L.; Grove, A. Yeast high mobility group protein HMO1 stabilizes chromatin and is evicted during repair of DNA double strand breaks. Nucleic Acids Res. 2015, 43, 5759–5770. 10.1093/nar/gkv498. PMID: 25979266.

22. Panday, A.; Xiao, L.; Gupta, A.; Grove, A. Control of DNA end resection by yeast Hmo1p affects efficiency of DNA end-joining. DNA Repair 2017, 53, 15–23. 10.1016/j.dnarep.2017.03.002. PMID: 28336179.

23. Gonzalez-Huici, V.; Szakal, B.; Urulangodi, M.; Psakhye, I.; Castellucci, F.; Menolfi, D.; Rajakumara, E.; Fumasoni, M.; Bermejo, R.; Jentsch, S.; et al. DNA bending facilitates the error-free DNA damage tolerance pathway and upholds genome integrity. EMBO J. 2014, 33, 327–340. 10.1002/embj.201387425. PMID: 24473148.

24. Bi, X. Mechanism of DNA damage tolerance. World J. Biol. Chem. 2015, 6, 48–56. 10.4331/wjbc.v6.i3.48. PMID: 26322163.

25. Branzei, D.; Psakhye, I. DNA damage tolerance. Curr. Opin. Cell Biol. 2016, 40, 137–144. 10.1016/j.ceb.2016.03.015.

26. Santisteban MS, Arents G, Moudrianakis EN, Smith MM. Histone octamer function in vivo: mutations in the dimer–tetramer interfaces disrupt both gene activation and repression. EMBO J. 1997 May 1;16(9):2493–506. doi: 10.1093/emboj/16.9.2493.PMID: 9171362

27. Hyland EM, Cosgrove MS, Molina H, Wang D, Pandey A, Cottee RJ, Boeke JD. Insights into the role of histone H3 and histone H4 core modifiable residues in Saccharomyces cerevisiae. Mol Cell Biol. 2005 Nov;25(22):10060–70. doi: 10.1128/MCB.25.22.10060-10070.2005.PMID: 16260619

28. Masumoto H, Hawke D, Kobayashi R, Verreault A. A role for cell-cycle-regulated histone H3 lysine 56 acetylation in the DNA damage response. Nature. 2005 Jul 14;436(7048):294–8. doi: 10.1038/nature03714.PMID: 16015338

29. Maas NL, Miller KM, DeFazio LG, Toczyski DP. Cell cycle and checkpoint regulation of histone H3 K56 acetylation by Hst3 and Hst4. Mol Cell. 2006 Jul 7;23(1):109–19. doi: 10.1016/j.molcel.2006.06.006.PMID: 16818235

30. English CM, Adkins MW, Carson JJ, Churchill ME, Tyler JK. Structural basis for the histone chaperone activity of Asf1. Cell. 2006 Nov 3;127(3):495–508. doi:10.1016/j.cell.2006.08.047.PMID: 17081973

31. Yu Q, Kuzmiak H, Zou Y, Olsen L, Defossez PA, Bi X. Saccharomyces cerevisiae linker histone Hho1p functionally interacts with core histone H4 and negatively regulates the establishment of transcriptionally silent chromatin. J Biol Chem. 2009 Jan 9;284(2):740–50. doi: 10.1074/jbc.M806274200. Epub 2008 Nov 18.PMID: 19017647

32. Morgan BA, Mittman BA, Smith MM. The highly conserved N-terminal domains of histones H3 and H4 are required for normal cell cycle progression. Mol Cell Biol. 1991 Aug;11(8):4111–20. doi: 10.1128/mcb.11.8.4111-4120.1991.PMID: 2072911

33. Yu C, Palumbo MJ, Lawrence CE, Morse RH. Contribution of the histone H3 and H4 amino termini to Gcn4p- and Gcn5p-mediated transcription in yeast. J Biol Chem. 2006 Apr 7;281(14):9755–64. doi: 10.1074/jbc.M513178200. Epub 2006 Feb 4.PMID: 16461773

34. Siler J, Xia B, Wong C, Kath M, Bi X. Cell cycle-dependent positive and negative functions of Fun30 chromatin remodeler in DNA damage response. DNA Repair (Amst). 2017 Feb;50:61–70. doi: 10.1016/j.dnarep.2016.12.009. Epub 2017 Jan 5.PMID: 28089177

35. Bi, X.; Yu, Q.; Siler, J.; Li, C.; Khan, A. Functions of Fun30 chromatin remodeler in regulating cellular resistance to genotoxic stress. PLoS ONE 2015, 10, e0121341. 10.1371/journal.pone.0121341. PMID: 25806814.

36. Angelov D, Vitolo JM, Mutskov V, Dimitrov S, Hayes JJ. Preferential interaction of the core histone tail domains with linker DNA. Proc Natl Acad Sci U S A. 2001 Jun 5;98(12):6599–604. doi: 10.1073/pnas.121171498. Epub 2001 May 29.PMID: 11381129

37. Ausio J, Dong F, van Holde KE. Use of selectively trypsinized nucleosome core particles to analyze the role of the histone “tails” in the stabilization of the nucleosome. J Mol Biol. 1989 Apr 5;206(3):451–63. doi: 10.1016/0022-2836(89)90493-2.PMID: 2716057

38. Ferreira H, Somers J, Webster R, Flaus A, Owen-Hughes T. Histone Tails and the H3 αN Helix Regulate Nucleosome Mobility and Stability. Mol Cell Biol. 2007 Jun;27(11):4037–48. doi: 10.1128/MCB.02229-06. Epub 2007 Mar 26.PMID: 17387148

39. Swygert SG, Peterson CL. Chromatin dynamics: interplay between remodeling enzymes and histone modifications. Biochim Biophys Acta. 2014 Aug;1839(8):728–36. doi: 10.1016/j.bbagrm.2014.02.013. Epub 2014 Feb 28.PMID: 24583555

40. Morrison EA, Bowerman S, Sylvers KL, Wereszczynski J, Musselman CA. The conformation of the histone H3 tail inhibits association of the BPTF PHD finger with the nucleosome. Elife. 2018 Apr 12;7:e31481. doi: 10.7554/eLife.31481.PMID: 29648537

41. Meas R, Smerdon MJ, Wyrick JJ. The amino-terminal tails of histones H2A and H3 coordinate efficient base excision repair, DNA damage signaling and postreplication repair in Saccharomyces cerevisiae. Nucleic Acids Res. 2015 May 26;43(10):4990–5001. doi: 10.1093/nar/gkv372. Epub 2015 Apr 20.PMID: 25897129

42. Beranek DT. Distribution of methyl and ethyl adducts following alkylation with monofunctional alkylating agents. Mutat Res. 1990; 231: 11–30. PMID: 2195323.

43. Hsiang YH, Hertzberg R, Hecht S, Liu LF. Camptothecin induces protein-linked DNA breaks via mammalian DNA topoisomerase I. J Biol Chem. 1985; 260: 14873–14878. PMID: 2997227.

44. Avemann K, Knippers R, Koller T, Sogo JM. Camptothecin, a specific inhibitor of type I DNA topoisomerase, induces DNA breakage at replication forks. Mol Cell Biol. 1988; 8: 3026–3034. PMID: 2850477

45. Elford HL. Effect of hydroxyurea on ribonucleotide reductase. Biochem Biophys Res Commun. 1968; 33: 129–135. PMID: 4301391.

46. Poli J, Tsaponina O, Crabbé L, Keszthelyi A, Pantesco V, Chabes A, Lengronne A, Pasero P. dNTP pools determine fork progression and origin usage under replication stress. EMBO J. 2012; 31:883–94. doi: 10.1038/emboj.2011.470. PMID: 22234185

47. White CL, Suto RK, Luger K. Structure of the yeast nucleosome core particle reveals fundamental changes in internucleosome interactions EMBO J. 2001 Sep 17;20(18):5207–18. doi: 10.1093/emboj/20.18.5207.PMID: 11566884

48. Dai J, Hyland EM, Yuan DS, Huang H, Bader JS, Boeke JD. Probing nucleosome function: a highly versatile library of synthetic histone H3 and H4 mutants. Cell. 2008 Sep 19;134(6):1066–78. doi: 10.1016/j.cell.2008.07.019.PMID: 18805098

49. Aslam A, Logie C. Histone H3 serine 57 and lysine 56 interplay in transcription elongation and recovery from S-phase stress. PLoS One. 2010 May 26;5(5):e10851. doi: 10.1371/journal.pone.0010851.PMID: 20520775

50. Manohar M, Mooney AM, North JA, Nakkula RJ, Picking JW, Edon A, Fishel R, Poirier MG, Ottesen JJ. Acetylation of histone H3 at the nucleosome dyad alters DNA-histone binding. J Biol Chem 2009; 284:23312–21; PMID:19520870; 10.1074/jbc.M109.003202

51. Simon M, North JA, Shimko JC, Forties RA, Ferdinand MB, Manohar M, Zhang M, Fishel R, Ottesen JJ, Poirier MG. Histone fold modifications control nucleosome unwrapping and disassembly. Proc Natl Acad Sci U S A 2011; 108:12711–6;).

52. Suzuki Y, Horikoshi N, Kato D, Kurumizaka H. Crystal structure of the nucleosome containing histone H3 with crotonylated lysine 122. Biochem Biophys Res Commun. 2016 Jan 15;469(3):483–9. doi: 10.1016/j.bbrc.2015.12.041. Epub 2015 Dec 13.PMID: 26694698

53. Hustedt, N.; Gasser, S.M.; Shimada, K. Replication checkpoint: Tuning and coordination of replication forks in s phase. Genes 2013, 4, 388–434. [CrossRef] [PubMed]

54. Lehmann K, Felekyan S, Kühnemuth R, Dimura M, Tóth K, Seidel CAM, Langowski J. Dynamics of the nucleosomal histone H3 N-terminal tail revealed by high precision single-molecule FRET. Nucleic Acids Res. 2020 Feb 20;48(3):1551–1571. doi: 10.1093/nar/gkz1186.PMID: 31956896

55. Bauerle, K.T.; Kamau, E.; Grove, A. Interactions between N- and C-terminal domains of the Saccharomyces cerevisiae high-mobility group protein HMO1 are required for DNA bending. Biochemistry 2006, 45, 3635–3645. 10.1021/bi0522798. PMID: 16533046

56. Xiao, L.; Williams, A.M.; Grove, A. The C-terminal domain of yeast high mobility group protein HMO1 mediates lateral protein accretion and in-phase DNA bending. Biochemistry 2010, 49, 4051–4059. 10.1021/bi1003603. PMID: 20402481.

57. Kamau, E.; Bauerle, K.T.; Grove, A. The Saccharomyces cerevisiae high mobility group box protein HMO1 contains two functional DNA binding domains. J. Biol. Chem. 2004, 279, 55234–55240. 10.1074/jbc.M409459200. PMID: 15507436.

58. Morales V, Richard-Foy H. Role of Histone N-Terminal Tails and Their Acetylation in Nucleosome Dynamics. Mol Cell Biol. 2000 Oct;20(19):7230–7. doi: 10.1128/MCB.20.19.7230-7237.2000.PMID: 10982840

